# Microbiota disruption unleashes inflammatory immunity to dietary antigens through impaired short-chain fatty acid–GPCR signaling

**DOI:** 10.64898/2026.12.09.772388

**Authors:** Nicholas Usher, Kay L. Fiske, Elaine Kouame, Ella K. DuRie, Li Chen, Gwen M. Taylor, Tierney Kauffman, Daria Esterhazy, Terence S. Dermody, Bana Jabri

## Abstract

**Background & Aims:** Celiac disease (CeD) is characterized by inflammatory T_H_1 responses to dietary gluten, but the environmental factors that trigger loss of immune tolerance remain poorly understood. Certain enteric viruses can promote T_H_1 immunity to dietary antigens, whereas others do not. We investigated whether disruption of the intestinal microbiota, a consequence of antibiotic exposure, can enable an otherwise weakly inflammatory reovirus to trigger T_H_1 responses to dietary antigens and identified the microbial signals that restrain this response.

**Methods:** OVA-reactive OT-II CD4+ T cells were transferred into antibiotic-treated or germ-free mice before reovirus infection and dietary antigen exposure. The roles of microbiota-derived short-chain fatty acids (SCFAs) and their G protein-coupled receptors (GPCRs) were investigated using metabolite supplementation, pharmacologic agonists, and receptor-deficient mice. HLA-DQ2-restricted gliadin-reactive CD4+ T cells were used to assess the relevance of these findings to gluten-specific immunity.

**Results:** Antibiotic treatment or germ-free conditions markedly enhanced reovirus-induced T_H_1 differentiation of dietary antigen-specific CD4+ T cells without consistently increasing early viral RNA levels. Antibiotic treatment reduced intestinal SCFA levels, and SCFA supplementation suppressed virus-induced T_H_1 differentiation. Pharmacologic activation of GPR41, GPR43, or GPR109A similarly restrained T_H_1 responses, whereas combined receptor deficiency enhanced them. Importantly, microbiota depletion also unleashed T_H_1 differentiation of HLA-DQ2-restricted gliadin-reactive CD4+ T cells, an effect attenuated by SCFA supplementation.

**Conclusions:** Impaired SCFA–GPCR signaling from microbiota disruption unleashes the inflammatory potential of an otherwise harmless enteric virus, promoting T_H_1 immunity to dietary antigens. These findings highlight the need to consider environmental exposures, such as antibiotic use, when investigating microbial triggers of immune-mediated diseases.

**What You Need to Know:** *Background and Context:* Previous studies have shown that certain enteric viruses, but not others, can trigger inflammatory T_H_1 responses to dietary antigens and disrupt intestinal immune tolerance. Whether environmental factors associated with Western lifestyles, particularly antibiotic use and the resulting alterations in the gut microbiota, increase susceptibility to virus-induced loss of oral tolerance remains unknown.

*New Findings:* Antibiotic-induced microbiota depletion increases T_H_1 responses to dietary antigens following infection with an otherwise nonpathogenic reovirus, including on HLA-DQ2-restricted gliadin-reactive CD4+ T cells. Microbiota-derived short-chain fatty acids maintain intestinal immune homeostasis through GPCR signaling, preventing virus-induced loss of tolerance to dietary antigens.

*Limitations:* This study focuses on the initiation of CD4+ T-cell responses to dietary antigens, including gluten, in mouse models. Future studies will need to identify the cellular compartments in which GPCR signaling maintains intestinal immune tolerance.

*Clinical Research Relevance:* These findings reveal how antibiotic-induced disruption of microbiota-derived metabolites may enable otherwise nonpathogenic enteric viruses to break immune tolerance to dietary antigens, providing a mechanistic framework for investigating environmental triggers of celiac disease.

*Basic Research Relevance:* This study identifies microbiota-derived short-chain fatty acid– GPCR signaling as a mechanism maintaining intestinal immune homeostasis by restraining virus-induced T_H_1 responses to dietary antigens. It establishes the microbial metabolic environment as a critical determinant of whether enteric viral infection disrupts immune tolerance.

**Short Summary:** Gut bacteria produce molecules that help regulate immune responses to food during intestinal viral infections. Antibiotic-related disruption of these bacteria may weaken this protection.

**Graphical Abstract:** 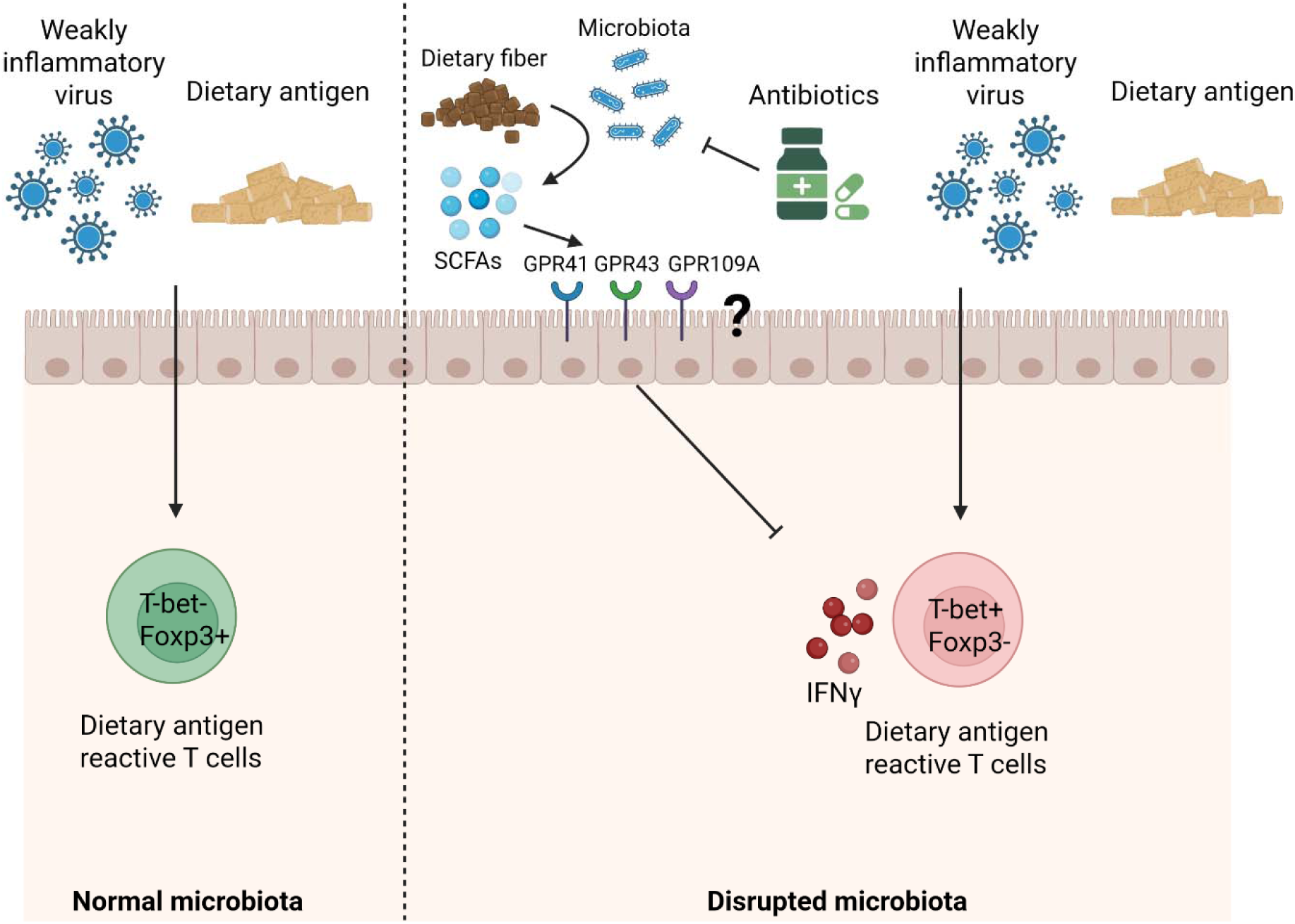

## Introduction

Celiac disease (CeD) is an immune-mediated disorder triggered by dietary gluten and characterized by a T_H_1-dominated CD4+ T-cell response that drives inflammation and destruction of the small intestinal mucosa [1]. CeD affects approximately 1% of the global population, with pooled estimates of 1.4% based on serological testing and 0.7% based on biopsy-confirmed disease. CeD incidence has increased substantially in industrialized countries over recent decades [2,3]. The only currently available treatment is lifelong gluten avoidance. While improved diagnosis has contributed to increased disease recognition, the rising incidence of CeD points to an important role for environmental factors in triggering disease in genetically susceptible individuals.

Nearly all people with CeD express the HLA class II molecules HLA-DQ2 or HLA-DQ8, which present deamidated gluten peptides to gluten-reactive CD4+ T cells [4,5]. However, these alleles are common in the general population and insufficient to cause disease, raising the fundamental question of which environmental exposures promote the transition from tolerance to inflammatory immunity against dietary gluten. Enteric viral infections have emerged as one potential trigger. In mice, specific strains of reovirus [6] and murine norovirus [7] can redirect responses to newly encountered dietary antigens from peripheral regulatory T-cell (pTreg) differentiation toward inflammatory T_H_1 differentiation. Importantly, not all enteric viral infections have the same capacity to promote inflammatory responses to dietary antigens, suggesting that additional factors determine whether infection disrupts oral tolerance [6–8].

The intestinal microbiota may be one such determinant. Early-life antibiotic exposure has been associated with increased CeD risk in several population-based studies [9–10], while alterations in microbiota composition have been identified before disease onset in genetically at-risk children [11–13]. Beyond these epidemiological associations, the microbiota is known to influence the maintenance of intestinal immune tolerance. Germ-free and antibiotic-treated animals have impaired oral tolerance [14–16], and commensal bacteria are known to promote regulatory immune responses through several mechanisms, including production of short-chain fatty acids (SCFAs), such as acetate, propionate, and butyrate [17–22]. In addition to their characterized direct effects on T cells, SCFAs can act through G protein-coupled receptors (GPCRs), including GPR41, GPR43, and GPR109A, to regulate immune and epithelial cell function and promote a tolerogenic intestinal environment. These observations raise the possibility that microbiota-derived metabolites maintain intestinal homeostasis and determine the magnitude of inflammatory responses to dietary antigens during enteric infection.

Recent studies have identified alterations in SCFAs or SCFA-associated microbial communities in connection to celiac disease development. Reduced fecal concentrations of acetate and butyrate have been reported in active CeD, alongside impaired microbial carbohydrate metabolism and loss of fiber-degrading *Prevotella* species in the duodenum [23]. An independent study identified reductions in the abundance of butyrate-producing taxa *Faecalibacterium, Anaerostipes* and *Gemmiger*, in patients with CeD [24]. Notably, a recent cross-cohort study identified depletion of selected butyrate-producing bacterial species in samples that were collected before disease diagnosis, suggesting that altered microbiota state may precede clinically established CeD [25]. These findings suggest that changes in microbiota metabolism may influence susceptibility to CeD, but how they may contribute mechanistically remains unknown.

The microbiota can either promote or restrict enteric viral infections [26–34], but how the microbiota modulates the capacity of viruses to affect responses against unrelated antigens is not well-characterized. The intestinal protist *Tritrichomonas arnold* restrains virus-induced T_H_1 immunity against dietary antigen [35], but whether other microbiota-derived metabolites modulate the capacity of enteric viruses to promote inflammatory responses to dietary antigens is unknown.

Here, we show that antibiotic treatment or germ-free housing unleashes T_H_1 responses to dietary antigens following infection with T3D-RV, a reovirus strain that normally induces limited inflammatory responses. We identify microbiota-derived short-chain fatty acids (SCFAs) and their responsive G protein-coupled receptors (GPCRs) as key regulators restraining this response. Importantly, microbiota depletion enables similar heightened T_H_1 differentiation of HLA-DQ2-restricted gliadin-reactive CD4+ T cells. Together, these findings reveal how disruption of microbiota-derived metabolic signaling can unleash the inflammatory potential of an otherwise innocuous enteric virus, highlighting the need to consider interactions between environmental exposures and microbial infections when investigating triggers of immune-mediated diseases, including CeD.

## Materials and methods

### Mice and experimental design

C57BL/6 wild-type (WT) mice were purchased from The Jackson Laboratory and maintained under specific pathogen-free (SPF) conditions at the University of Chicago. RAG−/− OT-II+/− CD45.1+/+ mice were provided by Dr. Peter Savage and maintained at the University of Chicago. Mice deficient in GPR41 (FFAR3), GPR43 (FFAR2), and GPR109A (HCAR2) were provided by Dr. Francine Marques (Monash University). GPR41/43-deficient and GPR109A-deficient lines were subsequently generated through breeding with WT C57BL/6 mice. HLA-DQ2-expressing recipient mice and CD45.1+ gliadin-γ-1-specific TCR-transgenic donor mice were provided by Dr. Valerie Abadie.

Mice were analyzed at 7–9 weeks of age. Male and female mice were used at approximately equivalent frequencies and randomized to experimental groups. Genetic experiments used littermate or colony-matched controls. Sample sizes were determined from anticipated effect sizes based on previous experiments and animal availability. Individual mice were considered biological replicates. Investigators were not blinded during treatment or data acquisition. For lamina propria (LP) analyses, samples yielding fewer than 50 transferred OT-II cells were excluded. Germ-free mice were housed in gnotobiotic isolators, with sterility routinely monitored by culture and 16S PCR. Animal procedures were approved by the University of Chicago Institutional Animal Care and Use Committee (Protocol 71966) and conducted in accordance with the NIH Guide for the Care and Use of Laboratory Animals. Mice were euthanized by CO -based methods followed by secondary cervical dislocation before tissue collection.

### Adoptive T-cell transfer and dietary antigen exposure

Naïve CD4+ T cells were isolated from the spleen and inguinal and mesenteric lymph nodes (mLNs) of RAG−/− OT-II+/− CD45.1+/+ mice by negative selection (Miltenyi Biotec). Unless otherwise indicated, 4 × 10 OT-II cells were transferred by retro-orbital injection under isoflurane anesthesia one day before infection. For gliadin-reactive T-cell experiments, 1 × 10 CD45.1+ gliadin-γ-1-specific TCR-transgenic CD4+ T cells were transferred using the same procedure.

One day after transfer, mice were inoculated by oral gavage with 3 × 10 plaque-forming units (PFU) of reovirus T3D-RV or T1L and placed on an ovalbumin (OVA)-containing diet (Envigo TD130362; 10 mg/kg ovalbumin). For gliadin-reactive T-cell experiments, HLA-DQ2-expressing recipients received 3 mg of cognate gliadin peptide by oral gavage at the time of infection. mLNs were analyzed at day 4 post-infection (D4 pi), and small-intestinal LP was analyzed at D6 pi, as indicated.

### Antibiotic treatment, short-chain fatty acids, and pharmacological interventions

Mice received broad-spectrum antibiotics (Abx) in drinking water for 3 weeks before experimentation, consisting of metronidazole, ampicillin, and neomycin (1 mg/mL each) and vancomycin (0.5 mg/mL). Where indicated, antibiotic-containing drinking water was supplemented with sodium acetate (150 mM), sodium butyrate (100 mM), sodium propionate (150 mM), or a mixture of acetate (67.5 mM), butyrate (40 mM), and propionate (25.9 mM; ABP). Nicotinic acid (niacin; 25 mM) was also used as a GPR109A agonist.

Additional pharmacological interventions included the GPR41 agonist AR420626 (0.2 mg/kg), the GPR43 agonist EMD371725 (5 mg/kg), and the histone deacetylase inhibitor trichostatin A (2 mg/kg), administered by intraperitoneal injection every other day. DMSO/PBS vehicle controls were used where relevant. Complete reagent information is provided in Supplementary Methods.

### Germ-free reconstitution

Germ-free mice were reconstituted by oral gavage with fecal microbiota from SPF C57BL/6 mice at 7 and 4 days before infection. Detailed preparation methods are provided in Supplementary Methods.

### Reovirus preparation

Recombinant T1L reovirus was generated by plasmid-based rescue from cloned viral cDNAs. The T3D-RV reassortant contained the S1 and L2 gene segments from T1L and the remaining eight segments from type 3 Dearing (T3D). Reoviruses were propagated in L929 cells, purified by density-gradient centrifugation, and titrated by plaque assay. Complete production and purification procedures are described in Supplementary Methods.

### Tissue isolation and flow cytometry

mLNs and small-intestinal LP were collected at the indicated timepoints. mLNs were digested with collagenase VIII. LP cells were isolated following removal of Peyer’s patches, EDTA-mediated epithelial stripping, collagenase digestion, and Percoll enrichment.

Transferred antigen-specific CD4+ T cells were identified using CD45.1 expression and the appropriate flow-cytometric gating strategy. T helper 1 (T_H_1) and peripheral regulatory T-cell (pTreg) phenotypes were assessed by intracellular T-bet and Foxp3 staining. For intracellular IFNγ detection, isolated cells were stimulated ex vivo for 2 hours with phorbol 12-myristate 13-acetate (50 ng/mL), ionomycin (500 ng/mL), and GolgiStop before staining.

Flow cytometry was performed on a Cytek Aurora and analyzed using FlowJo software. Standardized gates were applied uniformly across experimental groups within each experiment. Detailed tissue preparation, staining procedures, and antibody information are provided in Supplementary Methods.

### Quantitative PCR

RNA was isolated from intestinal epithelial preparations, mLNs, and fecal material using RNeasy extraction kits (Qiagen). Following reverse transcription, reovirus S4 RNA was quantified by SYBR Green real-time PCR and normalized to *gapdh* expression. Relative transcript abundance was calculated using the 2^−ΔΔCt method. Additional analytical details and primer sequences are provided in Supplementary Methods.

### Short-chain fatty acid quantification

Short-chain fatty acids (SCFAs) were extracted from weighed fecal or cecal material using 80% methanol containing internal standards and analyzed by gas chromatography–mass spectrometry (GC-MS) following pentafluorobenzyl bromide derivatization, using a protocol adapted from Haak et al. [36]. Acetate, butyrate, and propionate were quantified using authentic standards and calibration curves. Analyte signals were normalized to internal standards, and concentrations were determined relative to sample mass. Detailed extraction, derivatization, and analytical procedures are provided in Supplementary Methods.

### Quantification and statistical analysis

Statistical analyses were performed using GraphPad Prism 10. Individual mice were considered biological replicates, and data from at least two independent experiments were pooled unless otherwise indicated. Data are presented as mean ± SEM. Data distributions and variances were visually inspected for major deviations from parametric assumptions. Two-group comparisons were analyzed using unpaired two-tailed Student’s t tests, while multiple-group comparisons were analyzed using one-way or two-way ANOVA, with Tukey’s post hoc multiple-comparison testing as appropriate. The statistical tests, sample sizes, and P values are specified in the corresponding figure legends. P values below .05 were considered statistically significant (****P < .0001, ***P < .001, **P < .01, *P < .05).

## Results

### Microbiota depletion amplifies virus-driven T_H_1 immunity to dietary antigen

To determine whether the intestinal microbiota regulates virus-induced inflammatory responses to dietary antigen, mice were treated with broad-spectrum antibiotics (Abx), injected with naïve CD45.1+ OT-II CD4+ T cells, infected with reovirus, and exposed to an ovalbumin (OVA)-containing diet (Figure 1A). At day 4 post-infection (D4pi), Abx treatment markedly increased T-bet+Foxp3− OT-II differentiation in the mesenteric lymph nodes (mLNs) following infection with T3D-RV, a reovirus strain that normally induces limited inflammatory responses to dietary antigen (Figure 1B). Abx treatment also enhanced T_H_1 differentiation following infection with T1L, which induced a robust response even in the absence of microbiota depletion (Figure 1C).

**Figure 1.**
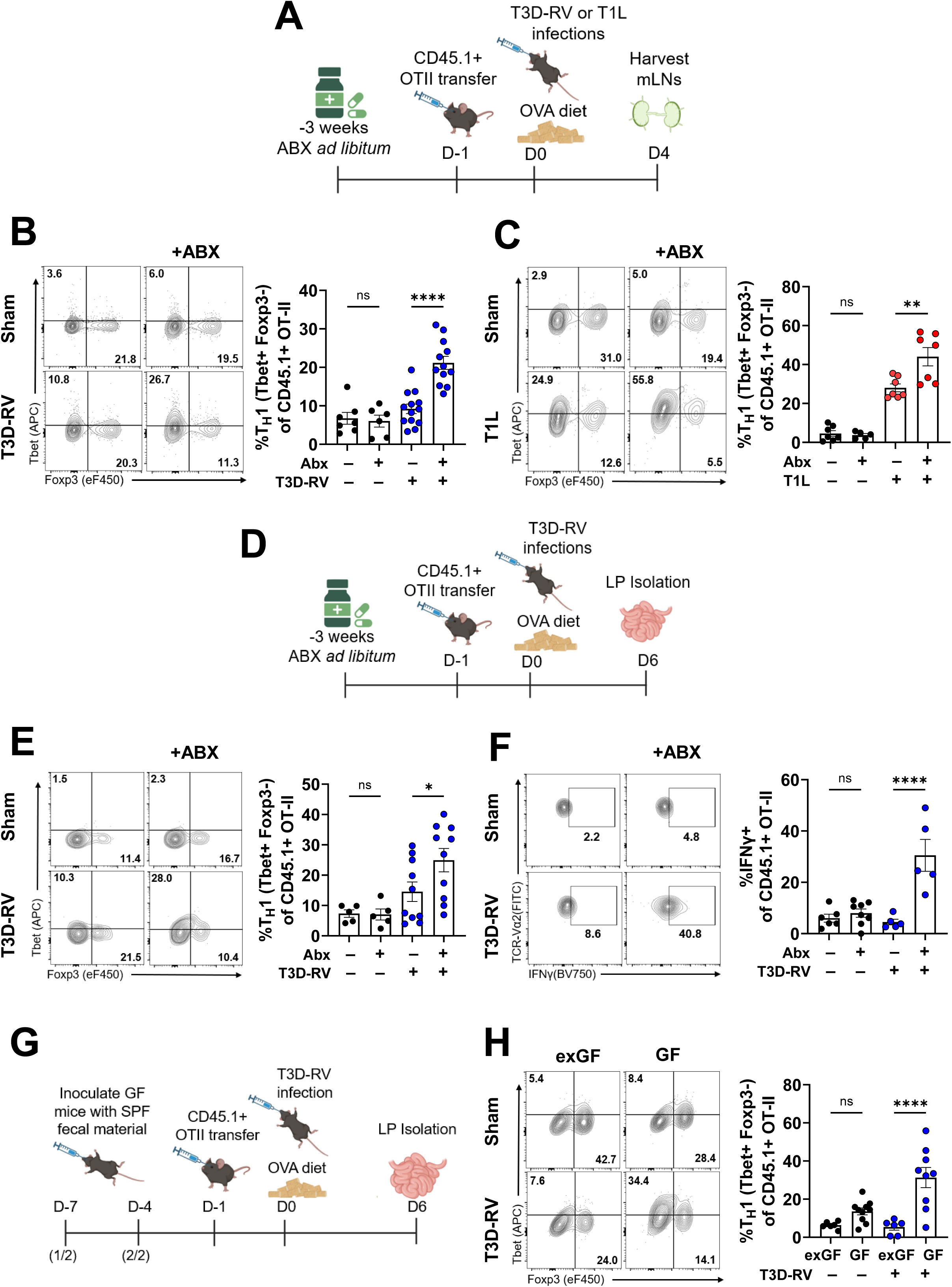
Microbiota depletion amplifies reovirus-induced T_H_1 differentiation of dietary antigen-reactive CD4+ T cells. **(A)** Experimental design. C57BL/6 mice were treated with broad-spectrum antibiotics (Abx) in the drinking water for 3 weeks prior to adoptive transfer of naïve CD45.1+ OT-II CD4+ T cells. One day later, mice were inoculated perorally with 3 × 10 PFU T3D-RV or T1L and placed on an ovalbumin (OVA)-containing diet. Mesenteric lymph nodes (mLNs) were harvested at day 4 post-infection (D4 pi). **(B)** Representative flow cytometry plots and quantification of T-bet+Foxp3− OT-II cells in the mLNs of sham or T3DRV-infected mice treated with or without Abx at D4 pi. Sham (n=7), Abx (n=6), T3D-RV (n=13), T3D-RV+Abx (n=12). (**C**) Same as B but with T1L instead of T3DRV. Sham (n=7), Abx (n=5), T1L (n=7), T1L+Abx (n=7). **(D)** Experimental design for analysis of the intestinal lamina propria (LP) at D6 pi. **(E)** Representative flow cytometry plots and quantification of T-bet+Foxp3− OT-II cells in the LP of sham- or T3D-RV-infected mice treated with or without Abx at D6 pi. Sham (n=5), Abx (n=5), T3D-RV (n=10), T3D-RV+Abx (n=10). **(F)** Representative flow cytometry plots and quantification of IFNγ-producing OT-II cells in the LP at D6 pi following ex vivo PMA and ionomycin stimulation. Sham (n=6), Abx (n=8), T3D-RV (n=5), T3D-RV+Abx (n=5). **(G)** Experimental design for analysis of intestinal LP in germ-free or reconstituted mice. **(H)** Representative flow cytometry plots and quantification of T-bet+Foxp3− OT-II cells following T3D-RV infection in germ-free (GF) mice and microbiota-reconstituted GF mice. Ex-GF (n=7), GF (n=10), T3D-RV+Ex-GF (n=9), T3D-RV+GF (n=10). Data are pooled from 2–3 independent experiments and shown as mean ± SEM. Statistical significance was determined by ordinary two-way ANOVA with Tukey’s multiple-comparison test. ****, *P* < 0.0001, ***, *P* < 0.001, **, *P* < 0.01, *, *P* < 0.05; ns, not significant. **Alt text:** Experimental schematics and flow-cytometry data showing that microbiota depletion enhances reovirus-induced T_H_1 differentiation of dietary antigen-reactive OT-II CD4+ T cells. Antibiotic treatment increases T-bet-positive Foxp3-negative OT-II cells following T3D-RV or T1L infection in mesenteric lymph nodes, and increases T-bet expression and IFNγ production following T3D-RV infection in intestinal lamina propria. Germ-free mice have greater T_H_1 differentiation than microbiota-reconstituted controls.

The enhanced response to T3D-RV persisted in the small-intestinal lamina propria (LP) at D6pi, where Abx-treated mice exhibited increased T-bet expression and IFNγ production by OT-II cells (Figure 1D–F). Similarly, germ-free (GF) mice displayed greater T3D-RV-induced T_H_1 differentiation in the LP than microbiota-reconstituted GF mice (Figure 1G–H), supporting a role for microbiota loss rather than an antibiotic-specific effect. Abx treatment did not increase early T3D-RV RNA levels in intestinal tissues, mLNs, or feces (Figure S1A–C), suggesting that increased early viral burden was unlikely to account for the enhanced T_H_1 response. Together, these findings demonstrate that microbiota depletion amplifies reovirus-induced T_H_1 immunity to dietary antigen, including during infection with a strain that otherwise induces limited inflammatory priming.

### Short-chain fatty acids restrain virus-induced T_H_1 immunity to dietary antigen

Because antibiotic treatment reduced fecal acetate, propionate, and butyrate concentrations (Figure 2A), we investigated whether SCFA depletion contributed to enhanced virus-induced T_H_1 differentiation. Supplementation with butyrate or a mixture of acetate, butyrate, and propionate (ABP) reduced T-bet+Foxp3− OT-II differentiation in the mesenteric lymph nodes (mLNs) of Abx-treated, T3D-RV-infected mice at D4pi (Figure 2B–C). ABP supplementation similarly reduced IFNγ production by OT-II cells in the small-intestinal lamina propria (LP) at D6pi (Figure 2D).

**Figure 2.**
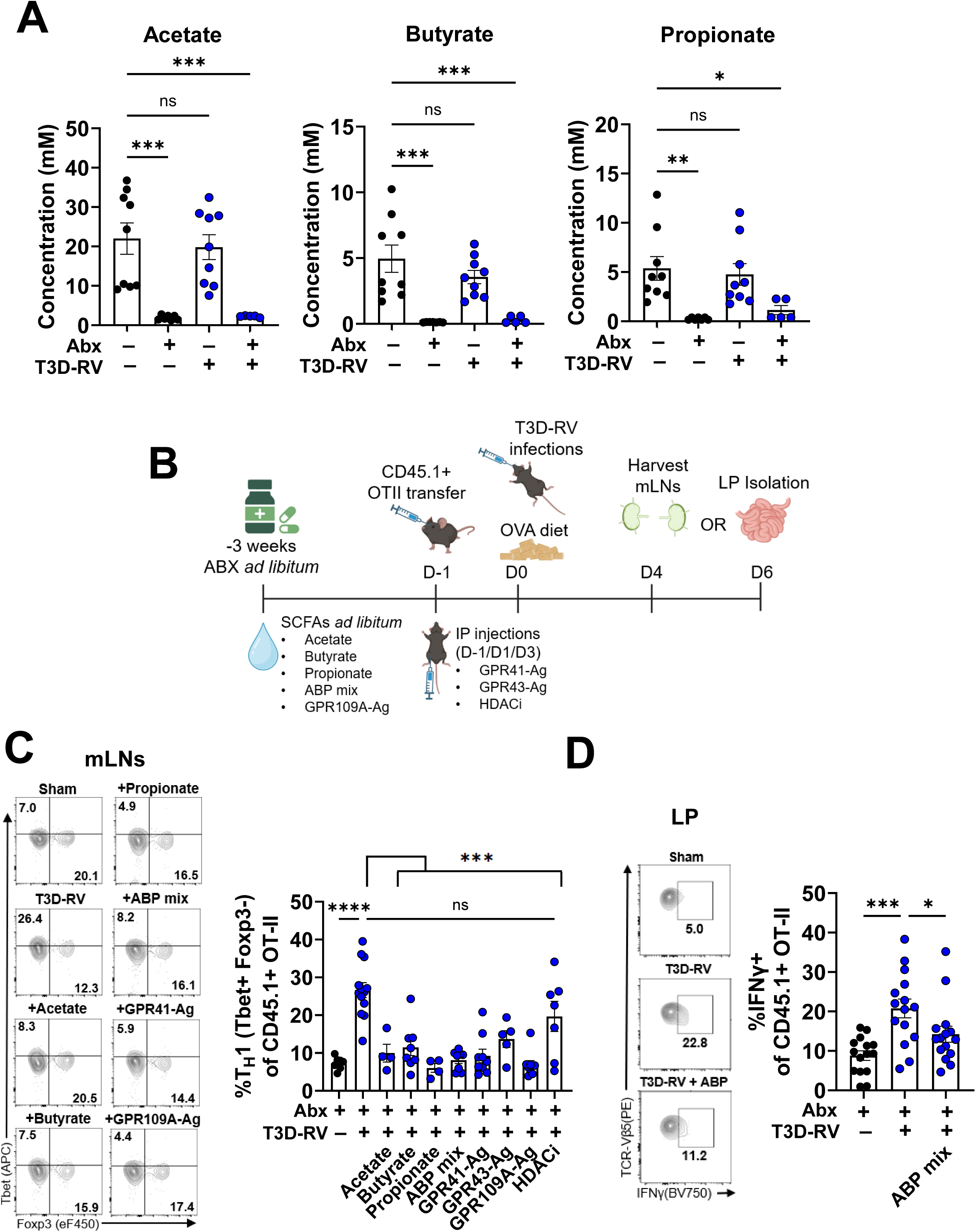
Short-chain fatty acid signaling restrains microbiota depletion-enhanced T_H_1 responses to dietary antigen. **(A)** Concentrations of acetate, butyrate, and propionate in fecal samples from mice inoculated or not with T3D-RV and treated or not with Abx. Sham (n=9), Abx (n=7), T3D-RV (n=9), T3D-RV+Abx (n=5). **(B)** Experimental design. C57BL/6 mice were treated with Abx in the drinking water for 3 weeks prior to adoptive transfer of naïve CD45.1+ OT-II CD4+ T cells. Mice were supplemented with the indicated short-chain fatty acids (SCFAs) or GPR109A agonist in the drinking water, or treated with GPR41 or GPR43 agonists or the HDAC inhibitor trichostatin A (TSA) by intraperitoneal injection. One day after adoptive transfer, mice were inoculated with T3D-RV and placed on an OVA-containing diet. mLNs were harvested at D4 pi or intestinal LP at D6 pi. **(C)** Representative flow cytometry plots and quantification of T-bet+Foxp3− OT-II cells in the mLNs at D4 pi in Abx-treated mice infected with T3D-RV and supplemented with acetate, butyrate, propionate, or a mixture of acetate, butyrate, and propionate (ABP), or treated with agonists of GPR41, GPR43, or GPR109A or TSA. Sham (n=7), T3D-RV (n=13), T3D-RV+Acetate (n=4), T3D-RV+Butyrate (n=8), T3D-RV+Propionate (n=4), T3D-RV+ABP mix (n=8), T3D-RV+GPR41Ag (n=9), T3D-RV+GPR43Ag (n=5), T3D-RV+GPR109A (n=9), T3D-RV+HDACi (n=7). **(D)** Representative flow cytometry plots and quantification of IFNγ-producing OT-II cells in the LP at D6 pi following T3D-RV infection and ABP supplementation. Cells were stimulated ex vivo with PMA and ionomycin before intracellular IFNγ staining. Sham (n=15), T3D-RV (n=15), T3D-RV+ABP mix (n=15). Each symbol represents one mouse. Data are pooled from 2–3 independent experiments and shown as mean ± SEM. Statistical significance was determined by ordinary one-way or two-way ANOVA with Tukey’s multiple-comparison test. ****, *P* < 0.0001, ***, *P* < 0.001, **, *P* < 0.01, *, *P* < 0.05; ns, not significant. **Alt text:** Metabolite measurements and flow-cytometry data showing that antibiotic treatment reduces fecal acetate, butyrate, and propionate and that SCFA supplementation suppresses virus-induced T_H_1 differentiation. Individual SCFAs and GPR agonists reduce T-bet-positive Foxp3-negative OT-II differentiation in antibiotic-treated mice, whereas HDAC inhibition does not reproduce this effect. ABP supplementation also reduces IFNγ production by intestinal OT-II cells.

SCFAs regulate immune responses through G protein-coupled receptor (GPCR) signaling and inhibition of histone deacetylases (HDACs) [20–22]. To investigate the contribution of these pathways, we treated mice with agonists of the SCFA-responsive receptors GPR41, GPR43, and GPR109A, or the HDAC inhibitor trichostatin A (TSA). Agonism of each receptor reduced T-bet+Foxp3− OT-II differentiation in Abx-treated, T3D-RV-infected mice, whereas TSA did not reproduce the suppressive effect of SCFAs under the conditions tested (Figure 2C). SCFA supplementation and GPR agonism also reduced T1L-induced T_H_1 differentiation under antibiotic treatment, although substantial inflammatory responses persisted despite these interventions; this is consistent with the ability of T1L to induce strong T_H_1 differentiation in mice untreated with antibiotics (Figure S2A).

Antibiotic treatment also reduced T-bet−Foxp3+ OT-II pTreg differentiation in the mLNs, while SCFA supplementation and GPR agonism increased pTreg frequencies under Abx conditions (Figure S3A–C). Neither SCFA supplementation nor GPR agonism substantially altered early reovirus S4 RNA levels (Figure S3E). Together, these findings indicate that SCFAs and activation of SCFA-responsive GPCRs restrain virus-induced T_H_1 differentiation and favor regulatory T-cell responses, without consistently altering early viral RNA burden.

### SCFA-responsive GPCRs restrain virus-induced T_H_1 differentiation to dietary antigen

To determine how SCFA-responsive GPCRs contribute to the regulation of virus-induced T_H_1 immunity, we examined mice deficient in GPR41 and GPR43, GPR109A, or all three receptors (Figure 3A). Following T3D-RV infection, combined GPR41/43/109A deficiency markedly increased T-bet+Foxp3− OT-II differentiation in the mLNs at D4pi, whereas partial receptor deficiency produced comparatively limited effects (Figure 3B). This phenotype extended to the intestinal LP, where combined receptor deficiency increased IFNγ production by OT-II cells to levels comparable to those observed in Abx-treated wild-type mice (Figure 3C). Comparison of individual GPR knockout animals at later timepoints further demonstrated that only combined deficiency produced strong enhancement of intestinal T_H_1 responses (Figure 3D). Similarly, combined GPR41/43/109A deficiency enhanced T1L-induced T_H_1 differentiation, whereas partial receptor deficiency produced comparatively limited effects (Figure S2B). Combined GPR deficiency also showed a trend toward reduced OT-II pTreg differentiation, although these effects were less pronounced (Figure S3D). Together with the suppressive effects of SCFA supplementation and receptor agonism, these findings support overlapping functions of GPR41, GPR43, and GPR109A in restraining virus-induced T_H_1 immunity to dietary antigen.

**Figure 3.**
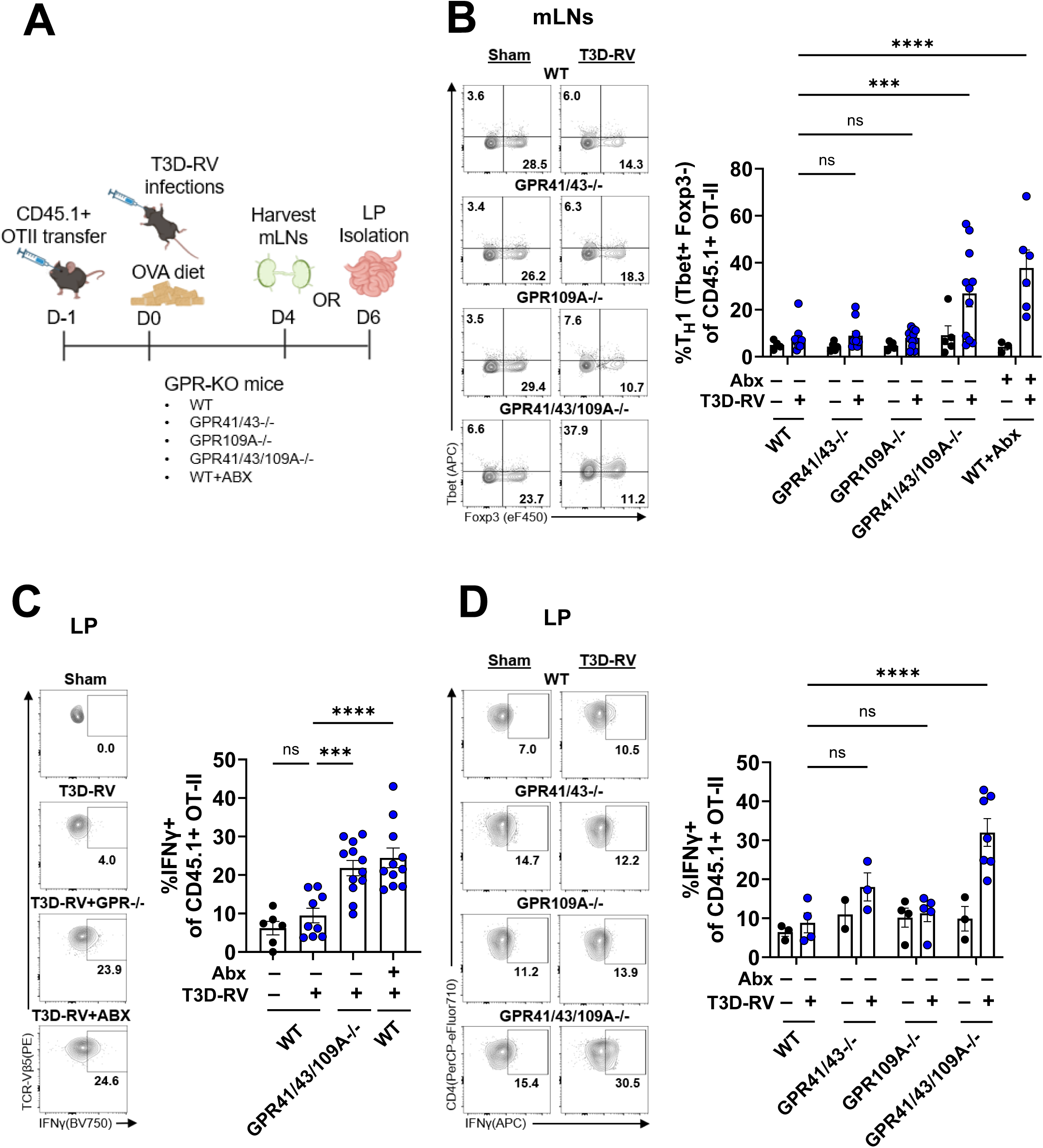
SCFA-responsive GPCRs restrain reovirus-induced T_H_1 differentiation of dietary antigen-reactive CD4+ T cells. **(A)** Experimental design. WT, GPR41/43-, GPR109A-, and GPR41/43/109A-deficient mice were adoptively transferred with naïve CD45.1+ OT-II CD4+ T cells. One day later, mice were inoculated with T3D-RV and placed on an OVA-containing diet. mLNs were harvested at D4 pi or intestinal LP at D6 pi. Abx-treated WT mice were included for comparison. **(B)** Representative flow cytometry plots and quantification of T-bet+Foxp3− OT-II cells in the mLNs at D4 pi following T3D-RV infection in WT, GPR41/43-, GPR109A-, and GPR41/43/109A-deficient hosts, with Abx-treated WT mice shown for comparison. WT Sham (n=4), GPR41/43 Sham (n=5), GPR109A Sham (n=5), GPRTKO Sham (n=5), Abx Sham (n=3), WT T3D-RV (n=10), GPR41/43 T3D-RV (n=10), GPR109A T3D-RV (n=12), GPRTKO T3D-RV (n=11), Abx T3D-RV (n=6). **(C)** Representative flow cytometry plots and quantification of IFNγ-producing OT-II cells in the LP at D6 pi in WT and GPR41/43/109A-deficient hosts following T3D-RV infection and antibiotic treatment. Sham (n=6), T3D-RV (n=9), T3D-RV+GPRTKO (n=12), T3D-RV+Abx (n=11). **(D)** Representative flow cytometry plots and quantification of IFNγ-producing OT-II cells in the LP at D6 pi in WT and GPR41/43-, GPR109A-, and GPR41/43/109A-deficient hosts following T3D-RV infection. WT Sham (n=3), GPR41/43 Sham (n=2), GPR109A Sham (n=4), GPRTKO Sham (n=3), WT T3D-RV (n=4), GPR41/43 T3D-RV (n=3), GPR109A T3D-RV (n=5), GPRTKO T3D-RV (n=7). Each symbol represents one mouse. Data are pooled from 2–3 independent experiments and shown as mean ± SEM. Statistical significance was determined by ordinary one-way or two-way ANOVA with Tukey’s multiple-comparison test. ****, *P* < 0.0001, ***, *P* < 0.001, **, *P* < 0.01, *, *P* < 0.05; ns, not significant. **Alt text:** Experimental schematic and flow-cytometry data showing that combined deficiency of GPR41, GPR43, and GPR109A enhances T3D-RV-induced T_H_1 differentiation of dietary antigen-reactive OT-II CD4+ T cells. Combined receptor deficiency increases T-bet-positive Foxp3-negative OT-II cells in mesenteric lymph nodes and IFNγ-producing OT-II cells in intestinal lamina propria, whereas partial receptor deficiency produces comparatively limited effects.

### Microbiota depletion amplifies virus-induced T_H_1 immunity to gliadin

To determine whether microbiota depletion similarly enhances virus-induced T_H_1 responses to gluten, the dietary antigen implicated in celiac disease (CeD), CD45.1+ gliadin-γ-1-reactive TCR-transgenic CD4+ T cells were transferred into HLA-DQ2-expressing mice prior to T3D-RV infection and gliadin peptide exposure (Figure 4A). Consistent with our findings using OVA-reactive OT-II cells, antibiotic treatment markedly enhanced T-bet+Foxp3− differentiation and IFNγ production by gliadin-reactive CD4+ T cells in the mesenteric lymph nodes (mLNs) at D4pi (Figure 4B–C). Supplementation with a mixture of acetate, butyrate, and propionate (ABP) was similarly capable of reducing T-bet+Foxp3− differentiation in Abx-treated, T3D-RV-infected mice (Figure 4D). Together, these findings demonstrate that microbiota depletion amplifies virus-induced T_H_1 immunity to HLA-DQ2-restricted gliadin peptides and that SCFA restoration restrains this inflammatory response, extending the relevance of microbiota-dependent immune regulation to an antigen directly implicated in CeD.

**Figure 4.**
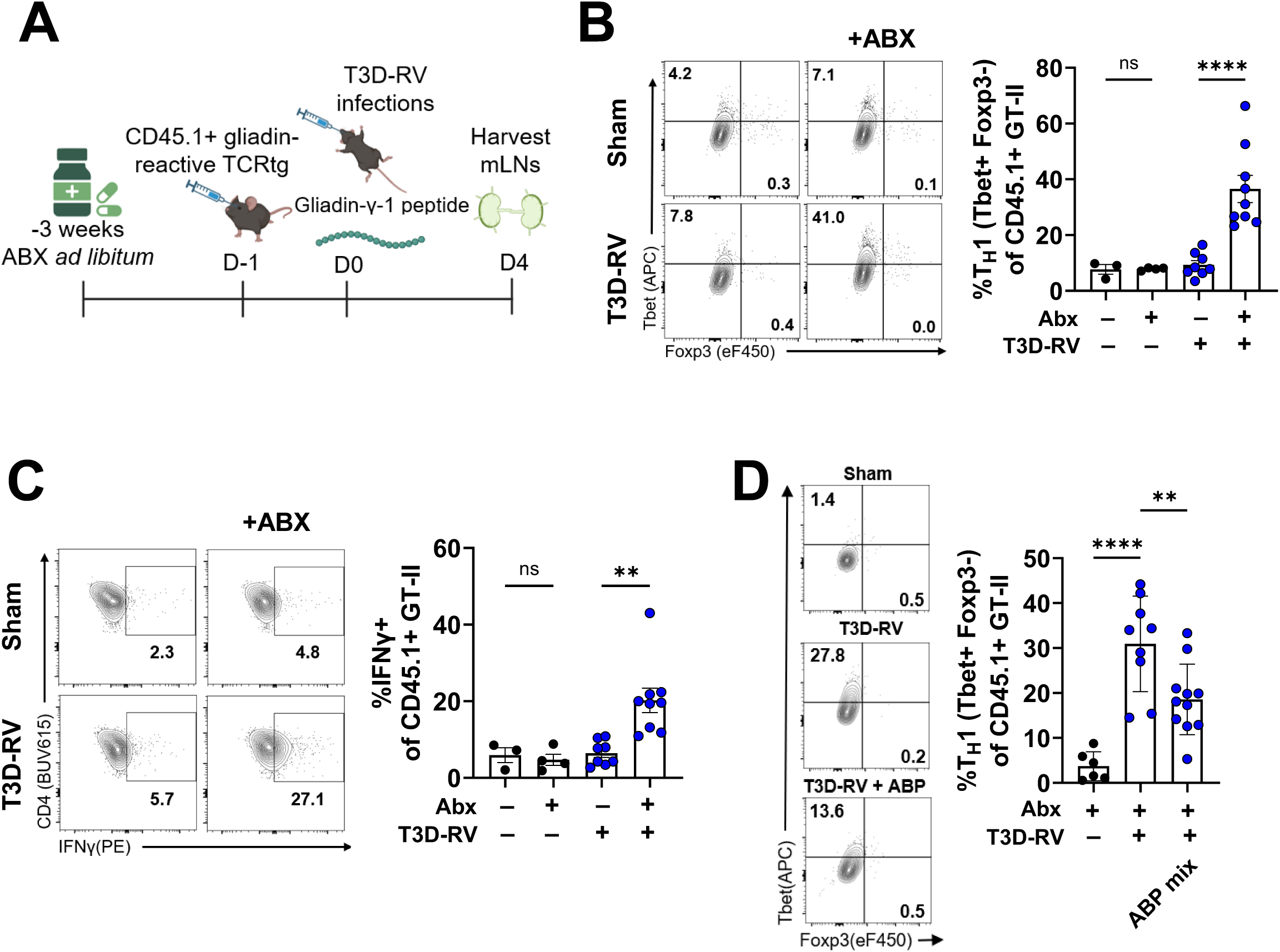
Microbiota depletion amplifies reovirus-induced T_H_1 differentiation of gliadin-reactive CD4+ T cells. **(A)** Experimental design. HLA-DQ2-expressing mice were treated with Abx for 3 weeks prior to adoptive transfer of CD45.1+ gliadin-reactive TCR-transgenic CD4+ T cells. One day later, mice were inoculated perorally with 3 × 10 PFU T3D-RV and administered gliadin peptide. mLNs were harvested at D4 pi. **(B)** Representative flow cytometry plots and quantification of T-bet+Foxp3− gliadin-reactive T cells in sham- or T3D-RV-infected mice treated with or without Abx. Sham (n=3), Abx (n=4), T3D-RV (n=8), T3D-RV+Abx (n=9). **(C)** Representative flow cytometry plots and quantification of IFNγ-producing gliadin-reactive T cells in the mLNs following ex vivo stimulation. Sham (n=3), Abx (n=4), T3D-RV (n=8), T3D-RV+Abx (n=9). **(D)** Representative flow cytometry plots and quantification of T-bet+Foxp3− gliadin-reactive T cells following T3D-RV infection with antibiotic treatment and with or without ABP supplementation. Sham (n=6), T3D-RV (n=9), T3D-RV+ABP mix (n=11). Each symbol represents one mouse. Data are pooled from 2 independent experiments and shown as mean ± SEM. Statistical significance was determined by ordinary one-way or two-way ANOVA with Tukey’s multiple-comparison test. ****, *P* < 0.0001, ***, *P* < 0.001, **, *P* < 0.01, *, *P* < 0.05; ns, not significant. **Alt text:** Experimental schematic and flow-cytometry data showing that microbiota depletion enhances T3D-RV-induced T_H_1 differentiation of HLA-DQ2-restricted gliadin-reactive CD4+ T cells. Antibiotic treatment increases T-bet expression and IFNγ production, while supplementation with acetate, butyrate, and propionate reduces T-bet-positive Foxp3-negative differentiation.

## Discussion

Our findings uncover a previously unrecognized interaction between the intestinal microbiota and enteric viral infection in determining whether immune responses to dietary antigens are tolerogenic or become inflammatory. Both antibiotic treatment and germ-free housing enhanced virus-induced T_H_1 differentiation of dietary ovalbumin antigen-reactive CD4+ T cells, accompanied by reduced pTreg differentiation. This shift occurred without a substantial increase in early viral burden, indicating that microbiota disruption alters the immunological consequences of infection rather than simply promoting viral replication. The observation that microbiota depletion similarly enhanced T_H_1 responses of HLA-DQ2-restricted gliadin-reactive T cells extends these findings to an antigen directly implicated in CeD. Together, these observations suggest that the inflammatory potential of an enteric virus is not an intrinsic property of the virus alone but also depends on the microbial environment in which infection occurs.

### SCFA-GPCR signaling and dietary antigen priming

SCFAs function in intestinal immune homeostasis, acting through both GPCRs and inhibition of HDACs [37–47]. In particular, butyrate and propionate promote the differentiation and accumulation of Foxp3+ regulatory T cells [20–22], establishing an important link between microbial metabolism and intestinal immune tolerance. HDAC inhibition modulates dendritic-cell cytokine production, including IL-12, a key driver of T_H_1 differentiation [48–49]. This axis provides a plausible mechanism by which SCFAs limit virus-induced inflammatory priming. However, our findings point to a prominent role for SCFA-responsive GPCR signaling in restraining virus-induced T_H_1 immunity to dietary antigens. The failure of pharmacological HDAC inhibition to reproduce the suppressive effects of SCFAs, together with the effects of GPCR stimulation and combined receptor deficiency, provides compelling evidence that GPCR signaling constitutes a major pathway by which microbiota-derived metabolites control inflammatory priming to dietary antigen during enteric infection. These observations do not exclude additional contributions from HDAC-dependent mechanisms.

The effectiveness of this regulatory network differs strikingly between reovirus strains. Whereas GPCR agonism strongly suppresses T3D-RV-induced T_H_1 differentiation, T1L retains the capacity to induce robust T_H_1 immunity despite GPCR activation. Thus, SCFA–GPCR signaling and the microbial metabolic environment impose a powerful but virus-dependent restraint on inflammatory immunity to dietary antigens. This distinction suggests that the capacity of an enteric virus to promote inflammatory immunity reflects both its own initiation of inflammatory responses and resistance to microbiota-dependent immune regulation.

The cellular targets by which SCFA-responsive GPCRs exert these effects remain to be established. These receptors are expressed by many intestinal immune and non-immune cells, including antigen-presenting cells, T cells, and epithelial cells. SCFA-GPCR signaling may integrate microbial metabolic signals with infection-induced inflammatory cues across several cellular compartments, although the relative contributions of these compartments remain unresolved.

### Relevance to CeD

CeD provides a particularly relevant setting in which to consider these findings. Although HLA-DQ2 or HLA-DQ8 expression and gluten exposure are central to disease development, only a minority of genetically susceptible individuals develop CeD [1,2,4,5]. This observation indicates that additional factors influence whether gluten-specific immune responses remain regulated or become pathogenic. Enteric viral infections and alterations in the intestinal microbiota have both been implicated as environmental influences, but their potential interaction is not well characterized [9–13].

Alterations in microbial SCFA metabolism may represent one mechanism linking microbiota disruption to CeD susceptibility. Studies of patients with CeD have identified reductions in microbial communities associated with SCFA metabolism, including changes detected before disease onset [23–25] These observations are consistent with a possible role for altered microbial metabolism in CeD susceptibility, although they do not establish whether reduced SCFA signaling precedes inflammatory immune priming or reflects established intestinal inflammation remains unknown.

Our findings suggest that altered SCFA metabolism may cooperate with enteric viral infections to promote inflammatory immunity against gluten. Microbiota disruption may change the immunological consequences of an enteric infection, allowing viral inflammatory signals that would otherwise be insufficient to promote T_H_1 differentiation of gluten-reactive CD4+ T cells. This interpretation is supported by findings made in our experiments using HLA-DQ2-expressing mice with gliadin-reactive T cells and provides a mechanistic framework linking microbial metabolism, viral infection, and inflammatory immunity against gluten.

The striking differences between reovirus strains are important to consider in interpreting epidemiological studies investigating the contribution of enteric infections to CeD. Identifying infections solely at the level of viral families or species may obscure substantial differences in the capacity of viruses to promote inflammatory immunity to dietary antigens. Our findings suggest that both viral strain and the microbial environment in which infection occurs should be considered when investigating associations between enteric viruses and CeD risk. This idea may help explain why associations between particular viral infections and CeD have been difficult to establish consistently across populations.

Such interactions may be particularly relevant during early childhood, when several immunological and environmental transitions overlap. Maternally transferred antibodies progressively wane, susceptibility to enteric infections evolves, the intestinal microbiota continues to mature, and gluten is introduced into the diet. Antibiotic treatment during this period may further disrupt microbial communities and reduce the availability of metabolites that normally support intestinal immune regulation. The convergence of these events could create transient windows during which infection is more likely to promote inflammatory priming of gluten-reactive T cells.

This perspective also may help interpret epidemiological associations between early-life antibiotic exposure and subsequent CeD risk. These associations are difficult to separate from the effects of the infections for which the antibiotics were prescribed. Our findings suggest that antibiotic-induced microbiota disruption could modify the immunological consequences of infection, rather than acting as an independent risk factor or serving only as a marker of infectious exposure. Thus, the timing and concurrence of antibiotic treatment, enteric infection, and gluten exposure may be particularly relevant. Prospective studies of genetically susceptible children should therefore examine whether antibiotic exposure and enteric viral infections interact to influence the subsequent development of celiac autoimmunity, rather than treating these exposures solely as independent risk factors.

Our results also reinforce the importance of judicious antibiotic use during early childhood. Although antibiotics remain essential when clinically indicated, avoiding unnecessary antibiotic treatment may have benefits beyond preventing antimicrobial resistance and preserving microbiota diversity, potentially including the maintenance of microbial metabolic pathways that protect against inappropriate inflammatory responses to dietary antigens. Whether this translates into a reduced risk of CeD remains to be established.

### Limitations

Our study focuses on how the intestinal microbiota regulates the initiation of inflammatory CD4+ T-cell responses to dietary antigens during enteric viral infection, rather than the subsequent development of CeD. Adoptive transfer of TCR-transgenic CD4+ T cells enables precise analysis of antigen-specific priming but does not fully reproduce the diversity and frequency of endogenous gluten-reactive T cells. Nevertheless, the use of both OVA-specific and HLA-DQ2-restricted gliadin-reactive T cells supports the broader relevance of this regulatory mechanism to dietary antigen-specific immunity.

Although antibiotic treatment and germ-free conditions induce changes beyond SCFA depletion, the complementary effects of SCFA supplementation, GPCR agonism, and receptor deficiency support a central role for SCFA–GPCR signaling. An important next step will be to identify the cellular compartments in which these receptors act to preserve intestinal immune tolerance. While early viral RNA levels were not significantly altered, potential contributions from differences in viral kinetics or innate immune responses remain to be investigated.

Although our findings in antibiotic-treated and germ-free mice, together with the effects of SCFA receptor agonists, support a role for microbiota-derived SCFAs, particularly butyrate and propionate, their anatomical sites of action remain to be established. While luminal SCFA concentrations are low in the proximal small intestine, their local availability at the epithelial interface remains poorly defined. Moreover, profound microbiota-dependent alterations in immune responses have been documented in the proximal small intestine. Further studies are needed to determine where and through which cellular compartments SCFAs regulate inflammatory T-cell priming to dietary antigens.

Gluten-specific T_H_1 CD4+ T-cell responses are required for CeD pathogenesis. Our study addresses how environmental factors, particularly microbiota disruption and enteric viral infection, interact to initiate these responses. It does not investigate the downstream mechanisms leading to villous atrophy, which involve additional pathways, including IL-15-dependent activation of cytotoxic intraepithelial lymphocytes [50,51].

## Acknowledgements

We thank Valerie Abadie for her assistance with the HLA-DQ2 and gliadin-γ-1-specific TCR-transgenic mice. We thank the University of Chicago Animal Resource Center, the University of Chicago Cytometry and Antibody Technology Center, the University of Chicago Human Disease and Discovery core for flow cytometry support, the University of Chicago Gnotobiotic Research Animal Facility for germ-free animal husbandry, and the Duchossois Family Institute Microbiome Metabolomics facility for metabolomic analysis.

## Declaration of interests

The authors declare no conflict of interests in this study.

## Author contributions

**Nicholas Usher:** Conceptualization, Methodology, Validation, Investigation, Formal analysis, Data curation, Visualization, Writing – original draft, Writing – review and editing. **Kay Fiske:** Resources, Methodology. **Ella DuRie:** Resources, Methodology. **Li Chen:** Investigation, Methodology. **Gwen Taylor:** Resources, Methodology, Writing – review and editing. **Elaine Kouame:** Conceptualization. **Tierney Kauffman:** Investigation, Methodology. **Daria Esterhazy:** Supervision, Writing – review and editing. **Terence Dermody:** Supervision, Resources, Writing – review and editing, Funding acquisition. **Bana Jabri:** Conceptualization, Supervision, Resources, Writing – review and editing, Project administration, Funding acquisition.

## Funding sources

This work was supported by the National Institutes of Health R01 DK098435 to Bana Jabri. Additional support was provided by Alba Tull and the Tull Family Foundation, the Heinz Endowments, and UPMC Children’s Hospital of Pittsburgh. The funders had no role in study design, data collection and interpretation, or the decision to submit the work for publication.

## Data availability

The data underlying this article are available within the article and its online supplementary material. Additional raw data are available from the corresponding author upon reasonable request.

---

**Figure S1.**
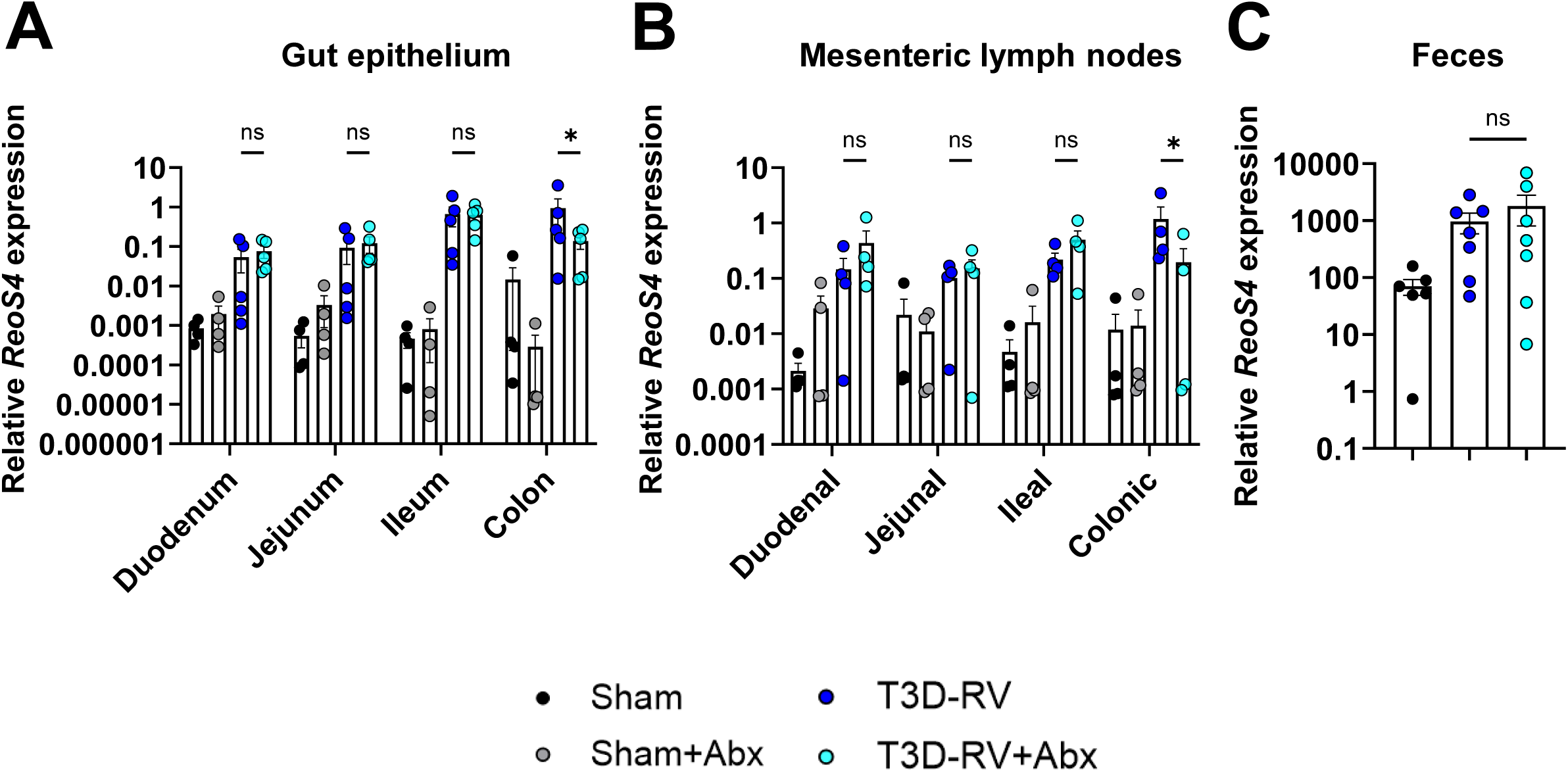
Antibiotic treatment does not substantially alter early T3D-RV burden. (A–B) Relative expression of reovirus S4 (ReoS4) RNA in **(A)** intestinal samples collected from duodenum, jejunum, ileum, and colon or **(B)** specific mesenteric lymph nodes at D2 pi from sham- or T3D-RV-infected mice treated with or without Abx. Sham (n=4), Abx (n=4), T3D-RV (n=5), T3D-RV+Abx (n=5). **(C)** Relative ReoS4 expression in fecal material at D2 pi following T3D-RV infection with or without Abx treatment. Sham (n=6), T3D-RV (n=7), T3D-RV+Abx (n=7). Expression was normalized to Gapdh. Each symbol represents one mouse. Data are pooled from 2 independent experiments and shown as mean ± SEM. Statistical significance was determined by ordinary one-way or two-way ANOVA with Tukey’s multiple-comparison test, as appropriate. ****, *P* < 0.0001, ***, *P* < 0.001, **, *P* < 0.01, *, *P* < 0.05; ns, not significant. **Alt text:** Quantitative PCR measurements of T3D-RV RNA in intestinal epithelial samples, mesenteric lymph nodes, and feces following infection with or without antibiotic treatment. Antibiotic treatment does not produce a consistent increase in early viral RNA burden across the tissues examined.

**Figure S2.**
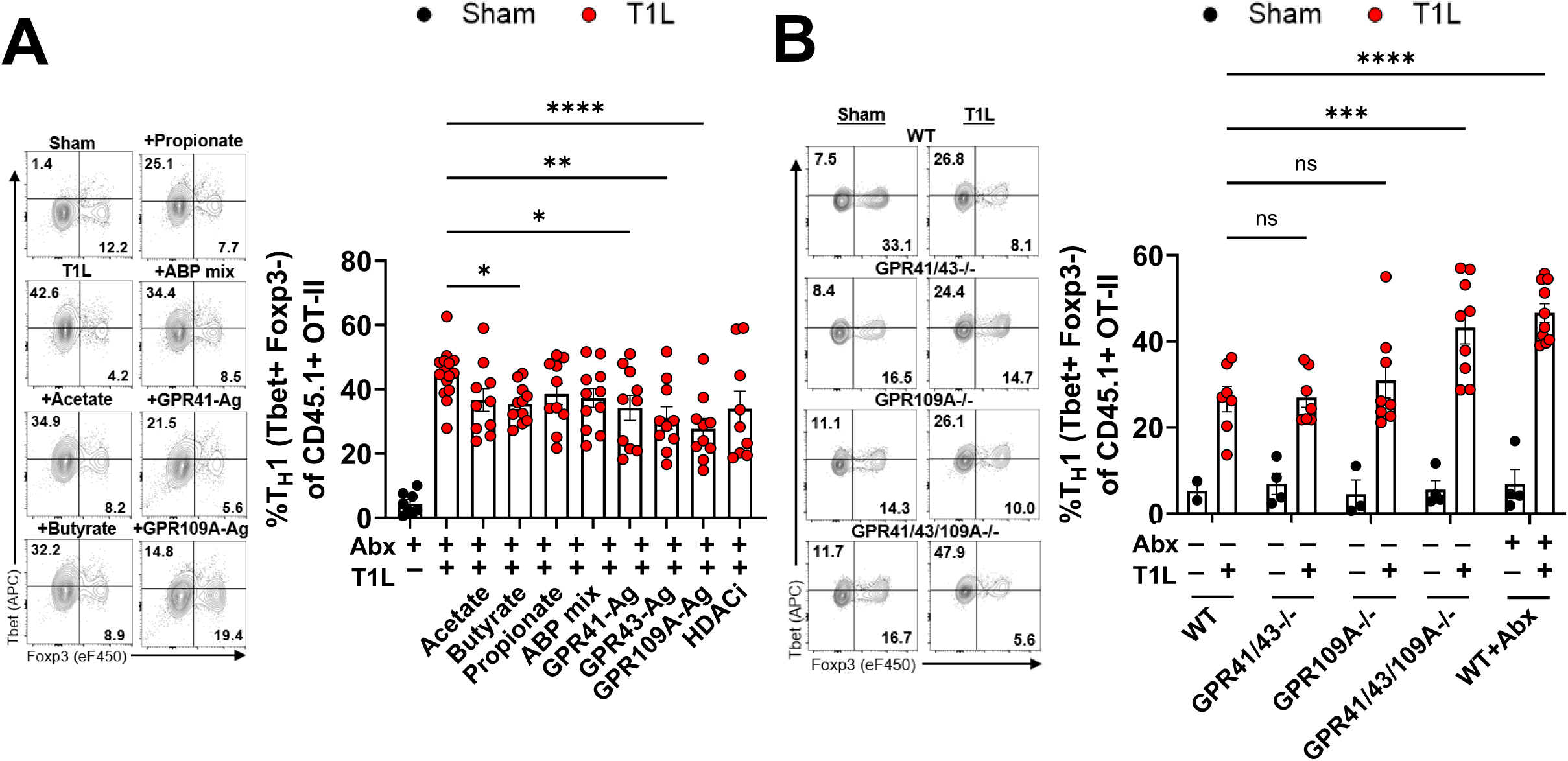
Extended analysis of SCFA- and GPR-dependent regulation of T1L-induced T_H_1 differentiation. (A) Representative flow cytometry plots and quantification of T-bet+Foxp3− OT-II cells in Abx-treated, T1L-infected mice supplemented with the indicated SCFAs or treated with GPR agonists or TSA. Sham (n=8), T1L (n=15), T1L+Acetate (n=10), T1L+Butyrate (n=11), T1L+Propionate (n=10), T1L+ABP mix (n=11), T1L+GPR41Ag (n=10), T1L+GPR43Ag (n=10), T1L+GPR109A (n=10), T1L+HDACi (n=9). **(B)** Representative flow cytometry plots and quantification of T-bet+Foxp3− OT-II cells following T1L infection in the indicated GPR-deficient hosts, with Abx-treated WT mice shown for comparison. WT Sham (n=2), GPR41/43 Sham (n=4), GPR109A Sham (n=3), GPRTKO Sham (n=4), Abx Sham (n=4), WT T1L (n=7), GPR41/43 T1L (n=7), GPR109A T1L (n=8), GPRTKO T1L (n=9), Abx T1L (n=10). Each symbol represents one mouse. Data are pooled from 2–3 independent experiments and shown as mean ± SEM. Statistical significance was determined by ordinary one-way or two-way ANOVA with Tukey’s multiple-comparison test. ****, *P* < 0.0001, ***, *P* < 0.001, **, *P* < 0.01, *, *P* < 0.05; ns, not significant. **Alt text:** Flow-cytometry data showing the effects of SCFA supplementation, GPR agonism, HDAC inhibition, and GPR deficiency on T1L-induced T_H_1 differentiation of dietary antigen-reactive OT-II CD4+ T cells. T1L induces substantial T-bet-positive Foxp3-negative OT-II differentiation under several conditions, including following SCFA supplementation or GPCR activation.

**Figure S3.**
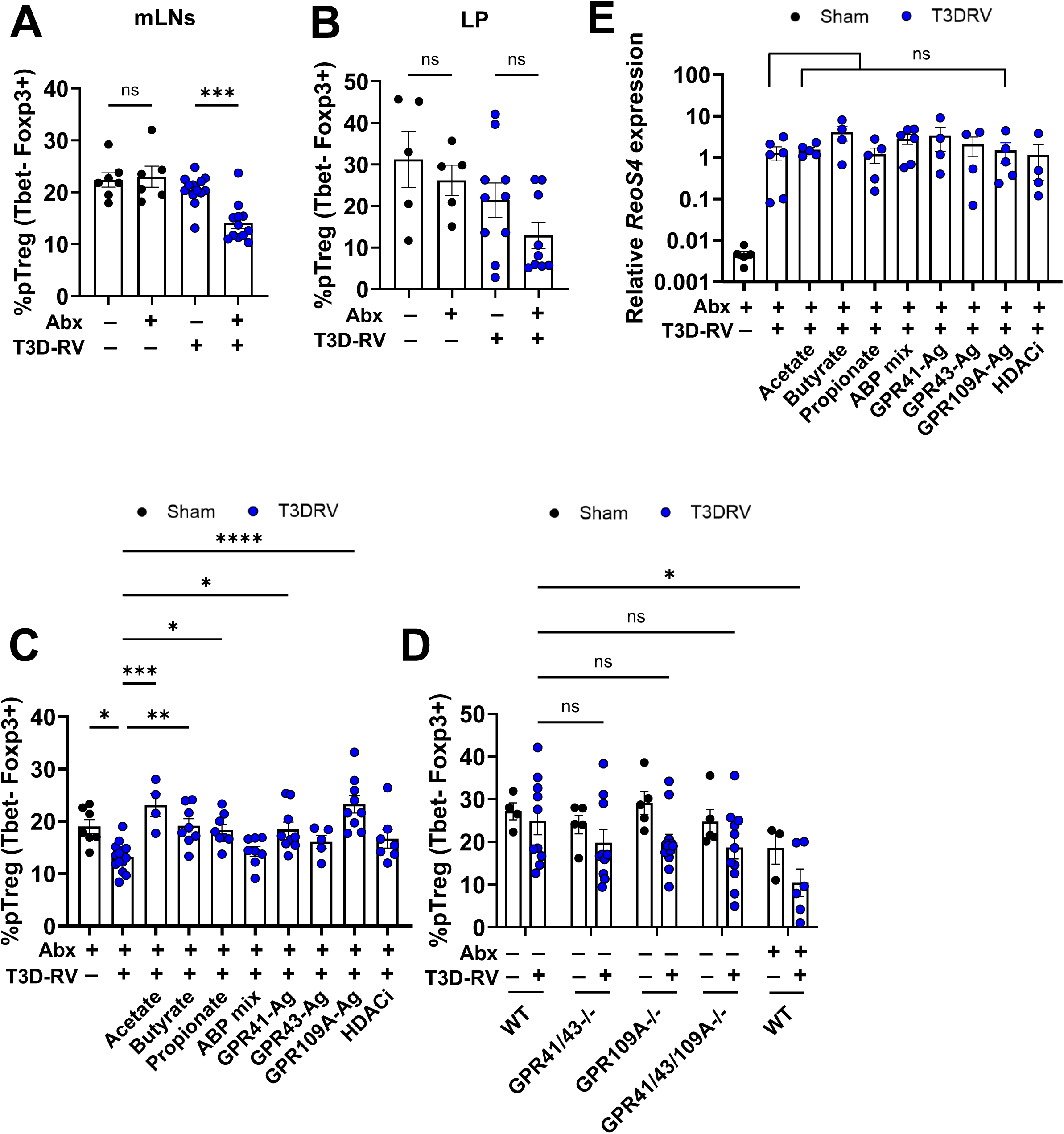
SCFA-GPR signaling regulates dietary antigen-specific pTreg differentiation without substantially altering early viral burden. (A) Frequency of T-bet−Foxp3+ OT-II pTregs in the mLNs at D4 pi following T3D-RV infection in mice treated with or without Abx. Sham (n=7), Abx (n=6), T3D-RV (n=13), T3D-RV+Abx (n=12). (B) Frequency of T-bet−Foxp3+ OT-II pTregs in the LP at D6 pi following T3D-RV infection in mice treated with or without Abx. Sham (n=5), Abx (n=5), T3D-RV (n=10), T3D-RV+Abx (n=10). (C) Frequency of T-bet−Foxp3+ OT-II pTregs in the mLNs at D4 pi in Abx-treated, T3D-RV-infected mice supplemented with the indicated SCFAs or treated with GPR agonists or TSA. Sham (n=7), T3D-RV (n=13), T3D-RV+Acetate (n=4), T3D-RV+Butyrate (n=8), T3D-RV+Propionate (n=4), T3D-RV+ABP mix (n=8), T3D-RV+GPR41Ag (n=9), T3D-RV+GPR43Ag (n=5), T3D-RV+GPR109A (n=9), T3D-RV+HDACi (n=7). **(D)** Frequency of T-bet−Foxp3+ OT-II pTregs following T3D-RV infection in WT and the indicated GPR-deficient hosts, with Abx-treated WT mice shown for comparison. Each symbol represents one mouse. WT Sham (n=4), GPR41/43 Sham (n=5), GPR109A Sham (n=5), GPRTKO Sham (n=5), Abx Sham (n=3), WT T3D-RV (n=10), GPR41/43 T3D-RV (n=10), GPR109A T3D-RV (n=12), GPRTKO T3D-RV (n=11), Abx T3D-RV (n=6). **(E)** Relative ReoS4 expression in the mLNs at D2 pi following T3D-RV infection in Abx-treated mice supplemented with the indicated SCFAs or treated with GPR agonists or TSA. Expression was normalized to Gapdh. Sham (n=5), T3D-RV (n=6), T3D-RV+Acetate (n=5), T3D-RV+Butyrate (n=4), T3D-RV+Propionate (n=5), T3D-RV+ABP mix (n=6), T3D-RV+GPR41Ag (n=4), T3D-RV+GPR43Ag (n=4), T3D-RV+GPR109A (n=5), T3D-RV+HDACi (n=4). Data are pooled from 2 independent experiments and shown as mean ± SEM. Statistical significance was determined by ordinary one-way or two-way ANOVA with Tukey’s multiple-comparison test, as appropriate. ****, *P* < 0.0001, ***, *P* < 0.001, **, *P* < 0.01, *, *P* < 0.05; ns, not significant. **Alt text:** Flow-cytometry and viral RNA measurements examining regulatory T-cell differentiation and viral burden during SCFA-GPR manipulation. Antibiotic treatment reduces T-bet-negative Foxp3-positive OT-II pTreg differentiation in mesenteric lymph nodes. Several SCFA and GPR interventions increase pTreg frequencies, and these treatments do not substantially alter early T3D-RV RNA levels.

## Notes

### Competing Interest Statement

The authors have declared no competing interest.

