## Supplemental methods for "Microbiota disruption unleashes inflammatory immunity to dietary antigens through impaired short-chain fatty acid–GPCR signaling"

**Supplementary Methods**

**Mouse strains, housing, and experimental procedures**

C57BL/6 wild-type (WT) mice were purchased from The Jackson Laboratory and maintained under specific pathogen-free conditions at the University of Chicago. RAG−/− OT-II+/− CD45.1+/+ mice were provided by Dr. Peter Savage and subsequently bred and housed at the University of Chicago. Mice deficient in GPR41/FFAR3, GPR43/FFAR2, and GPR109A/HCAR2 were provided by Dr. Francine Marques at Monash University. GPR41/43 double-deficient and GPR109A-deficient mice were derived through breeding with WT C57BL/6 mice. HLA-DQ2-expressing mice and CD45.1+ gliadin-γ-1-specific TCR-transgenic donor mice were provided by Dr. Valerie Abadie.

Mice were 7–9 weeks old at the time of analysis. Both male and female mice were included at approximately equivalent frequencies and randomized to experimental groups. Sample sizes were determined based on anticipated effect sizes from previous experiments and animal availability. Individual mice were considered the experimental unit. Investigators were not blinded during treatment or data acquisition. Samples yielding fewer than 50 recovered OT-II cells were excluded from lamina propria analyses.

Germ-free mice were maintained in gnotobiotic isolators at the University of Chicago Gnotobiotic Research Animal Facility. Sterility was routinely monitored by microbial culture and 16S PCR.

Animal husbandry and experimental procedures were approved by the University of Chicago Institutional Animal Care and Use Committee and performed in accordance with the NIH Guide for the Care and Use of Laboratory Animals. Mice were euthanized using CO₂-based methods followed by secondary cervical dislocation before tissue collection.

**Adoptive transfer and dietary antigen exposure**

CD4+ T cells were isolated from spleens and inguinal and mesenteric lymph nodes of RAG−/− OT-II+/− CD45.1+/+ donor mice. Naïve CD4+ T cells were purified by negative selection using a naïve CD4+ T-cell isolation kit (Miltenyi Biotec, catalog no. 130-104-453). Unless otherwise indicated, 4 × 10⁵ cells were transferred by retro-orbital injection under isoflurane anesthesia. For gliadin-γ-1-specific TCR-transgenic T-cell experiments, 1 × 10⁶ cells were transferred using the same procedure.

One day after adoptive transfer, mice were placed on an OVA-containing diet (Harlan Envigo TD130362, 10 mg/kg ovalbumin protein) and inoculated with 3 × 10⁸ PFU T3D-RV or T1L reovirus by oral gavage using a 22-gauge round-tip needle.

For gliadin-reactive T-cell experiments, recipients received 3 mg of cognate gluten peptide (GQPEQPQQSFPEQERPF, ElimBio) by oral gavage one day after adoptive transfer, concurrent with reovirus inoculation.

Mesenteric lymph nodes and small-intestinal lamina propria were collected at the timepoints specified in the respective figures.

**Antibiotic treatment and pharmacological interventions**

For microbiota-depletion experiments, mice received an antibiotic cocktail ad libitum in drinking water for 3 weeks before experimentation. The cocktail consisted of metronidazole (1 mg/mL), ampicillin (1 mg/mL), neomycin (1 mg/mL), and vancomycin (0.5 mg/mL).

For SCFA supplementation experiments, antibiotic-containing drinking water was supplemented with the indicated compounds:

| **Compound** | **Concentration** | **Supplier and catalog number** |
| --- | --- | --- |
| Sodium acetate | 150 mM | Sigma-Aldrich, 241245 |
| Sodium butyrate | 100 mM | Sigma-Aldrich, 303410 |
| Sodium propionate | 150 mM | Sigma-Aldrich, P1880 |
| Nicotinic acid (niacin) | 25 mM | Alfa Aesar, A12683 |

The combined acetate, butyrate, and propionate mixture (ABP) contained 67.5 mM acetate, 40 mM butyrate, and 25.9 mM propionate.

Additional pharmacological agents were administered by intraperitoneal injection every other day at the following doses:

| **Compound** | **Target or intervention** | **Dose** | **Supplier and catalog number** |
| --- | --- | --- | --- |
| AR420626 | GPR41 agonist | 0.2 mg/kg | Cayman Chemical, 17531 |
| EMD371725 | GPR43 agonist | 5 mg/kg | EMD Millipore, 371725 |
| Trichostatin A | Histone deacetylase inhibitor | 2 mg/kg | Selleck Chemicals, S1045 |

**Gnotobiotic colonization and fecal microbiota transfer**

Fresh fecal material was collected from specific pathogen-free C57BL/6 mice obtained from The Jackson Laboratory. Fecal material (20 mg) was suspended in 100 µL sterile phosphate-buffered saline (PBS) and homogenized thoroughly. The suspension was centrifuged at 500 × g for 5 minutes to pellet particulate material.

The resulting supernatant was administered to germ-free recipient mice by oral gavage at days 7 and 4 before the experimental infection. Germ-free and microbiota-reconstituted mice were maintained and analyzed as indicated in the corresponding experimental figures.

**Reovirus propagation and purification**

Spinner-adapted murine L929 (L) cells were grown in suspension or monolayer culture in Joklik's modified Eagle's minimal essential medium (SMEM; Lonza) supplemented with 5% fetal bovine serum (FBS; Gibco), 2 mM L-glutamine, 100 U/mL penicillin, 100 µg/mL streptomycin (Gibco), and 25 ng/mL amphotericin B (Sigma).

Recombinant strain type 1 Lang (T1L) reovirus was generated by plasmid-based rescue from cloned T1L complementary DNAs. The engineered reassortant strain T3D-RV was recovered following transfection of BHK-T7 cells with plasmid constructs encoding the S1 and L2 gene segments from T1L and the remaining eight segments from type 3 Dearing (T3D). At 3–5 days after transfection, cells were subjected to three freeze–thaw cycles, and virus was isolated by plaque purification on L-cell monolayers.

Purified reovirus virions were prepared from second- or third-passage L-cell lysate stocks. Viral particles were extracted from infected cell lysates using Vertrel XF (DuPont), layered onto 1.2–1.4 g/cm³ cesium chloride gradients, and centrifuged at 62,000 × g for 16 hours. Bands corresponding to virions (1.36 g/cm³) were collected and dialyzed in virion storage buffer containing 150 mM NaCl, 15 mM MgCl₂, and 10 mM Tris-HCl (pH 7.4). Infectious viral titers were determined by plaque assay using L-cell monolayers.

**Mesenteric lymph node and intestinal lamina propria isolation**

At the indicated experimental timepoints, mice were euthanized and mesenteric lymph nodes or small-intestinal tissues were collected.

Mesenteric lymph nodes were digested for 15 minutes at 37°C in RPMI medium (Corning) containing 10% FBS and 1 mg/mL collagenase VIII (Sigma-Aldrich, C2139). Isolated cells were subsequently processed for flow cytometry and intracellular T-bet/Foxp3 staining.

For small-intestinal lamina propria isolation, Peyer's patches were removed, and the intestines were opened longitudinally, washed with PBS, and cut into smaller pieces. To remove epithelial cells, intestinal fragments were incubated with gentle agitation in RPMI containing 1% FBS, 2 mM EDTA, and 1.5 mM MgCl₂ for 25 minutes at 37°C. This step was performed twice. The intestinal fragments were then collected using 100-µm filters and subjected to two successive 25-minute digestions at 37°C in RPMI containing 20% FBS and 100 U/mL collagenase VIII. The resulting cell suspensions were passed through 100-µm filters, resuspended in 40% Percoll, and centrifuged at 1,000 × g for 12 minutes at 4°C. Cell pellets were resuspended in PBS containing 10% FBS for subsequent staining and analysis.

**Flow-cytometric staining and analysis**

For intracellular IFNγ detection, isolated cells were incubated for 2 hours at 37°C in an atmosphere containing 5% CO₂, using RPMI medium supplemented with 50 ng/mL phorbol 12-myristate 13-acetate (PMA), 500 ng/mL ionomycin (Sigma), and 1.3 µL/mL GolgiStop (BD Biosciences).

Cell viability was assessed using LIVE/DEAD Fixable Aqua Dead Cell Stain (Life Technologies, L34966) or Zombie NIR Fixable Viability Kit (BioLegend, 423106).

Intracellular transcription-factor staining was performed using the Foxp3 fixation/permeabilization kit (eBioscience), while intracellular cytokine staining was performed using Cytofix/Cytoperm (BD Biosciences).

Single-color reference controls were prepared using compensation beads and used for spectral unmixing. Flow-cytometric data were acquired on a Cytek Aurora and analyzed using FlowJo software (TreeStar). Standardized gating boundaries were applied uniformly to experimental groups within individual experiments.

The following fluorophore-conjugated antibodies were used. Listed fluorophores represent the variants reported in the original experimental methods.

**Supplementary Table 1. Flow-cytometry antibodies**

| **Supplier** | **Antibody** | **Clone** | **Fluorophore(s)** |
| --- | --- | --- | --- |
| Thermo Fisher/eBioscience | Foxp3 | FJK-16s | eF450, PE-Cy7 |
| Thermo Fisher/eBioscience | T-bet | 4B10 | APC, PE, eF660 |
| Thermo Fisher/eBioscience | CD45 | 30-F11 | AF532, BV605 |
| BD Biosciences | CD4 | GK1.5 | BUV615, FITC, PE-Cy7, BV711 |
| BD Biosciences | CD19 | 1D3 | BUV563, BV605 |
| BD Biosciences | TCRβ | H57-597 | BUV737, PE-Cy7 |
| BD Biosciences | B220 | RA3-6B2 | PE-Cy7 |
| BD Biosciences | CD45.1 | A20 | BUV395, APC-Cy7, AF488 |
| BD Biosciences | IFNγ | XMG1.2 | PE, APC, AF488, FITC |
| BD Biosciences | Fc Block | 2.4G2 | — |
| BioLegend | TCR Vβ5.1/5.2 | MR9-4 | PE, BUV805 |
| BioLegend | TCR Vα2 | B20.1 | FITC |
| BioLegend | TCR Vβ1 | BL37.2 | PerCP-Cy5.5 |
| BioLegend | CD8α | 53-6.7 | BUV395, APC-Cy7, BV605 |

**RNA isolation and quantitative PCR**

Mesenteric lymph nodes were lysed in RLT buffer (Qiagen, 79216) containing β-mercaptoethanol, and RNA was extracted using the RNeasy Mini Kit (Qiagen, 74104).

For fecal RNA analyses, colonic contents were collected and frozen before RNA isolation using the RNeasy PowerFecal Pro Kit (Qiagen, 78404).

For regional intestinal epithelial preparations, cells recovered during the first EDTA incubation of intestinal tissue were collected by centrifugation and lysed in RLT buffer containing β-mercaptoethanol.

Complementary DNA was prepared using the SuperScript III First-Strand Synthesis System (Invitrogen), according to the manufacturer's instructions. Real-time quantitative PCR was performed in duplicate using either a Roche LightCycler 480 with SYBR Green (Clontech) or an Applied Biosystems 7500 Real-Time PCR System with Power SYBR Green Master Mix (Thermo Fisher Scientific). Relative transcript abundance was calculated using the 2^−ΔΔCt method and normalized to Gapdh expression.

**Supplementary Table 2. Quantitative PCR primers**

| **Gene** | **Forward primer (5′–3′)** | **Reverse primer (5′–3′)** |
| --- | --- | --- |
| Gapdh | AGGTCGGTGTGAACGGATTTG | TGTAGACCATGTAGTGAGGTCA |
| Reovirus S4 | CGCTTTTGAAGGTCGTGTATCA | CTGGCTGTGCTGAGATTGTTTT |

**SCFA extraction, derivatization, and GC-MS analysis**

Short-chain fatty acid extraction and pentafluorobenzyl bromide derivatization were performed using a method adapted from Haak et al. (2018; *Blood*, PMID 29674425).

Extraction solvent consisting of 80% methanol supplemented with internal standards and stored at −80°C was added to weighed fecal or cecal samples at a ratio of 100 mg sample per milliliter of extraction solvent. Samples were transferred into BeadRuptor tubes (Fisher, 15-340-154) and homogenized at 4°C using a Bead Mill 24 homogenizer (Fisher, 15-340-163) set to 1.6 m/s. Homogenization consisted of six 30-second cycles separated by 5-second intervals. The homogenized samples were centrifuged at 20,000 × g for 15 minutes at −10°C, and the resulting supernatants were used for metabolomic analysis. For derivatization, 100 µL metabolite extract was combined with 100 µL of 100 mM borate buffer (pH 10; Thermo Fisher, 28341), 400 µL of 100 mM pentafluorobenzyl bromide (MilliporeSigma, 90257) prepared in acetonitrile (Fisher, A955-4), and 400 µL n-hexane (Acros Organics, 160780010) in a capped mass-spectrometry autosampler vial (Microliter, 09-1200). The samples were incubated at 65°C for 1 hour in a Thermomixer C (Eppendorf), with shaking at 1,300 rpm. After cooling to room temperature, samples were centrifuged at 2,000 × g for 5 minutes at 4°C to permit phase separation. The hexane phase was transferred to an autosampler vial containing a glass insert, and the vial was sealed. For diluted measurements, 100 µL of the hexane phase was combined with 900 µL n-hexane in a separate autosampler vial. Concentrated and diluted preparations were analyzed.

GC-MS analysis was performed using an Agilent 7890A gas chromatograph coupled to an Agilent 5975C mass-selective detector operating in negative chemical ionization mode. Chromatographic separation was performed using an HP-5MSUI column (30 m × 0.25 mm internal diameter, 0.25 µm film thickness; Agilent Technologies, 19091S-433UI). Methane (99.999% purity) was used as the reagent gas. Samples were analyzed using a 1-µL split injection at a split ratio of 1:10. The oven temperature program consisted of a 1-minute hold at 60°C, followed by a temperature increase of 25°C/min to 300°C and a final hold of 2.5 minutes at 300°C. The inlet temperature was maintained at 280°C and the transfer-line temperature at 310°C. A 10-point calibration curve was prepared using acetate (100 mM), propionate (25 mM), butyrate (12.5 mM), and succinate (50 mM) standards.

Data were analyzed using MassHunter Quantitative Analysis software (version B.10, Agilent Technologies), with analyte identification confirmed by comparison with authentic standards. Normalized peak areas were calculated by dividing the raw peak areas of targeted analytes by the mean raw peak areas of the corresponding internal standards. Metabolite concentrations were determined per gram of fecal material.

**Statistical analysis and reporting**

Statistical analyses were conducted in GraphPad Prism 10. Data distributions and variances were visually inspected for major deviations from the assumptions of parametric testing.

Where appropriate, two-group comparisons were analyzed using unpaired two-tailed Student's t tests. Multiple-group comparisons were analyzed using one-way ANOVA with Tukey's post hoc multiple-comparison testing, or two-way ANOVA when experimental designs involved two factors. Data were pooled from a minimum of two independent experiments unless otherwise indicated and are presented as mean ± SEM. The individual mouse was considered the biological replicate. Statistical tests and P values are indicated in the corresponding figure legends. P values below .05 were considered significant, using the following notation: ****P < .0001, ***P < .001, **P < .01, and *P < .05.
